# Complete mitochondrial genome of the Assam Hill Goat (*Capra hircus*)

**DOI:** 10.64898/2026.12.03.771186

**Authors:** Luit M. Barkalita, Maradona Nath, Abhimanyu K. Singh, Savitri Kumari, Manas Das, Jupi Talukdar, Arpana Das, Dipak Bhuyan, Probodh Borah

## Abstract

**Background:** The Assam Hill Goat is the only registered goat breed from Assam, Northeast India, and only one complete mitochondrial genome of the breed is available in GenBank.

**Objective:** To assemble, annotate and verify a second mitochondrial genome of the breed and compare it with published goat mitochondrial genomes.

**Methods:** Reads carrying exact 31-mers of the goat reference mitochondrial genome (NC_005044.2) were recruited from whole-genome sequencing data of one animal and assembled by coverage-guided extension through a graph of 121-mers. The sequence was annotated by coordinate transfer from the deposited genome (QB018176.1), checked against per-base read counts and compared with 176 published goat mitochondrial genomes.

**Results:** The circular genome (GenBank QB350840) is 16,640 bp long (39.1% GC; mean read depth 673-fold) and contains 13 protein-coding, 22 transfer RNA and two ribosomal RNA genes and a 1,212-bp control region. It differs from the reference at three substitutions, one of which changes alanine 39 to valine in NADH dehydrogenase subunit 6, and at three single-base deletions in runs of identical bases. Reads confirm all differences except the length of one cytosine run. It differs from QB018176.1 at 34 substitutions, seven changing amino acids. At 20 of the 34 positions, QB018176.1 carries an allele that is rare or absent in other published goat genomes. The two genomes of the breed fall in one clade but are not each other’s closest relatives.

**Conclusion:** QB350840 is a read-verified second mitochondrial genome for the Assam Hill Goat and a resource for studies of maternal lineages in the breed.

## 1. Introduction

The Assam Hill Goat (AHG) is the only registered goat breed from the state of Assam in Northeast India. It is listed in the national breed registry of the Indian Council of Agricultural Research under accession INDIA_GOAT_0213_ASSAMHILL_06031, with a home tract covering Assam and Meghalaya (ICAR-NBAGR 2018). The breed is small-bodied and short-legged. The coat is usually white, often with black patches along the backline and on the legs, and both sexes have beards and short horns that are directed upwards and outwards (ICAR-NBAGR 2018).

The breed is kept mainly for meat and is valued for its prolificacy under low-input management conditions. Adult body weight ranges from about 15 to 26 kg, age at first kidding is about 337 to 447 days and average litter size is close to 1.6 (ICAR-NBAGR 2018; Sarma et al. 2019). Goat rearing constitutes an important component of smallholder livestock production in Assam, where the goat population is approximately 6.2 million (Government of Assam 2019). The breed is reared in the plains of the Brahmaputra and Barak valleys and in the hill districts, mostly in small flocks.

The vertebrate mitochondrial genome is a circular molecule of about 16.5 kb. It encodes 13 proteins, 22 transfer RNAs and two ribosomal RNAs and carries one long non-coding region (Boore 1999). The molecule is inherited through the maternal line and does not recombine, so it records maternal ancestry as a single linked unit. Based on the mitochondrial control region and the complete mitochondrial genomes, domestic goats are grouped into six maternal lineages, *i.e.*, haplogroups A, B, C, D, F and G. Haplogroup A is by far the most common and is found worldwide (Luikart et al. 2001; Naderi et al. 2007).

Despite the importance of mitochondrial genome sequences in understanding maternal ancestry, only one complete mitogenome of the Assam Hill Goat is currently available in GenBank (QB018176.1). The availability of an additional mitogenome would enable a preliminary assessment of mitochondrial sequence divergence within the breed and provide a basis for comparison with other domestic goat mitogenomes.

Mitochondrial DNA is present in multiple copies per cell, resulting in substantially greater mitochondrial than nuclear sequencing depth in whole-genome libraries. The mitochondrial genome can therefore be assembled directly from such libraries (Dierckxsens et al. 2017; Jin et al. 2020). Nuclear copies of mitochondrial DNA, known as nuclear mitochondrial DNA segments (NUMTs), are present in mammalian genomes and resemble the organelle sequence over short stretches (Song et al. 2008; Hazkani-Covo et al. 2010). They occur at nuclear sequencing depth and can therefore be distinguished from mitochondrial sequences based on differences in coverage.

We assembled and annotated the mitochondrial genome of an Assam Hill Goat from whole-genome sequencing data. The work had three objectives: the first was to assemble the organelle genome from the reads and to verify it against them; the second was to annotate the genome and describe its composition; the third was to measure its divergence from the previously reported mitogenome of the breed and other publicly available goat mitogenomes.

## 2. Materials and methods

### 2.1. Animal, sequencing and the whole-genome library

Genomic DNA was extracted from a blood sample obtained from a single Assam Hill Goat (Goat Research Station, AVFU, Burnihat, Assam). Sequencing was performed by a commercial sequencing service provider (Mediomix Diagnosis and Bioresearch, Hoodi, Bengaluru, India) on an Illumina platform in paired-end mode, with a read length of 151 bp. Read quality was assessed with FastQC v0.11.9 (Andrews 2010) and reads were trimmed with fastp v0.20.1 (Chen et al. 2018). Read numbers, base quality and coverage are summarized in Table 1. The mitochondrial genome was assembled directly from these reads, as described in Section 2.2. The raw reads have been deposited in the NCBI Sequence Read Archive (SRA) under BioProject accession PRJNA1393759.

**Table 1.** Sequencing, assembly and read-level verification of the mitochondrial genome. Read counts include both mates of each pair. Sequencing depths are reported per base across the 16,640-bp circular genome.

| **Parameter** | **Value** |
|---|---|
| ***Whole-genome sequencing*** |  |
| Platform and read length | Illumina, paired-end, 2 × 151 bp |
| Raw reads | 291,445,480 |
| Raw data accession (NCBI SRA) | BioProject PRJNA1393759 |
| Reads after trimming (fastp) | 275.31 million (94.46%) |
| Sequence retained | 38.5 Gb |
| Bases ≥ Q20 / ≥ Q30 | 97.27% / 91.51% |
| Mean nuclear coverage | ~13× (2.92 Gb genome) |
| ***Mitochondrial read collection and assembly*** |  |
| Reads with an exact 31-mer of NC_005044.2 | 90,306 (0.031%) |
| k-mer size; minimum k-mer count | 121; 5 |
| 121-mers above threshold | 16,494 (16,640 expected) |
| 121-mer coverage, median (minimum) | 116 (5) |
| Assembly | Closed circle, 16,640 bp; identical from three starting points |
| ***Read-level verification*** |  |
| Mean depth (minimum), all placed reads | 750× (104×) |
| Mean depth (minimum), bases ≥ Q30, ≤ 2 mismatches | 673× (71×) |
| Substitutions confirmed | 3 of 3 (573/575, 411/411 and 722/722 reads) |
| Single-base deletions confirmed | 2 of 3 (495/510 and 356/389 reads); 16S cytosine run unresolved |

### 2.2. Read recruitment and de novo assembly

Reads containing mitochondrial sequence were retrieved from both mate files by exact 31-mer matching against the goat reference mitogenome NC_005044.2, counting both strands and sampling every 30th position along each read. Canonical 121-mers were generated from the retrieved reads (Compeau et al. 2011), and k-mers occurring fewer than five times were discarded to remove sequencing errors. Assembly was initiated from the most abundant k-mer and extended one base at a time, selecting the most abundant successor at each step. Because nuclear copies of mitochondrial sequence occur at nuclear depth, about 13-fold here against several hundred-fold for the mitochondrial genome, this rule follows the mitochondrial sequence wherever the two differ. Extension stopped on return to the starting k-mer, yielding a complete circular sequence. The assembly was repeated from three starting points and with k-mer sizes of 99 and 141. The circular sequence was rotated to begin at the position corresponding to the start of NC_005044.2. Differences from NC_005044.2 were subsequently identified by pairwise alignment of the two sequences, which reports substitutions and insertions or deletions separately.

### 2.3. Annotation and sequence characteristics

Gene boundaries were transferred from GenBank record QB018176.1, which is a complete 16,640 bp mitochondrial genome of an Assam Hill Goat from Assam, carrying 38 annotated features. It was used instead of the goat reference mitogenome, NC_005044.2, because the reference annotates the 12S rRNA gene only from position 69 to 637 (569 bp), leaving the next 387 bp, up to tRNA-Val at position 1,025, unannotated, whereas QB018176.1, similar to other goat mitogenomes deposited in GenBank, annotates the full gene of 956 bp (Fig. 1b). NC_005044.2 was used only for mitochondrial read recruitment and as the coordinate system for reporting sequence differences; its sequence is complete, and only the annotated end of the 12S rRNA gene is affected. QB018176.1 starts in the control region, whereas the present sequence starts at tRNA-Phe, hence, QB018176.1 was first shifted by 1,212 bp. The two sequences were subsequently aligned without gaps, allowing direct transfer of gene boundary coordinates (Fig. 1a). Protein-coding genes were translated using the vertebrate mitochondrial genetic code (Barrell et al. 1979) and checked for internal stop codons. Base composition, AT skew, GC skew (Fig. 5b) and relative synonymous codon usage (RSCU) (Sharp et al. 1986) were computed from the annotated sequence, with stop codons excluded from the codon counts.

**Fig. 1.**
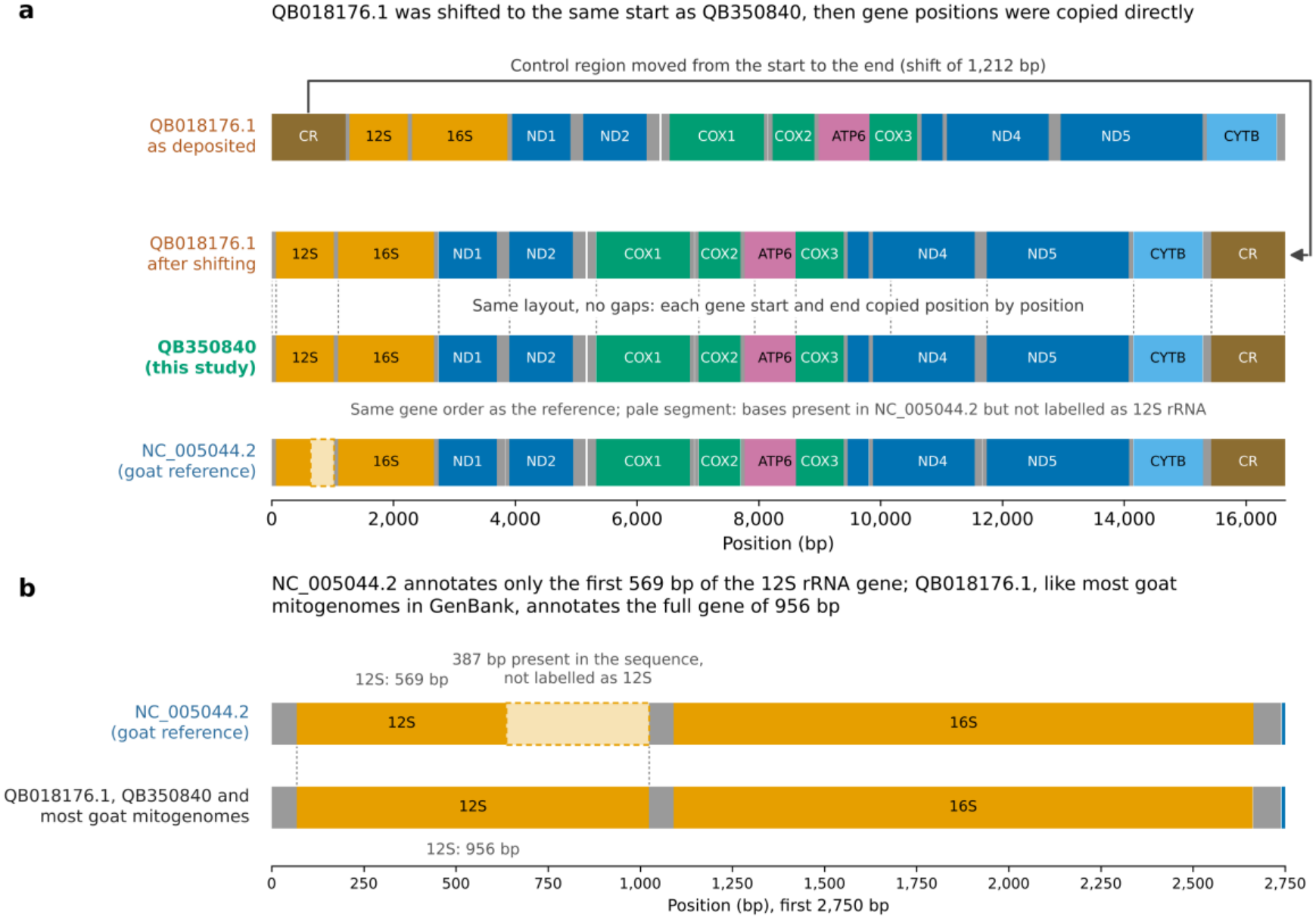
Transfer of the gene annotation to QB350840. (a) QB018176.1, the published Assam Hill Goat mitogenome, begins in the control region (CR). Moving the control region from the start to the end, a shift of 1,212 bp, gives the same start and gene layout as QB350840. (b) The first 2,750 bp of the reference and other published goat mitogenomes. The pale segment with dashed outline marks the 387 bp that are present in NC_005044.2 but not labelled as 12S rRNA; QB018176.1 annotates the full 956 bp gene

### 2.4. Comparative data set and phylogeny

All complete *Capra hircus* mitogenomes of 16,000 to 17,000 bp were retrieved from GenBank, yielding 176 records. Breed names were obtained from the record descriptions and were available for 21 of the 176 records. Thirteen mitogenomes of seven other *Capra* species and one *Ovis aries* mitogenome were retrieved for comparison and rooting. Published mitogenomes begin at different positions, and some are deposited in the reverse-complement orientation. All sequences were therefore rotated and, where necessary, reverse-complemented to a common origin before alignment. Sequences were aligned with FAMSA (Deorowicz et al. 2016). Pairwise p-distances were computed from the alignment with pairwise deletion of gapped and ambiguous columns. The dataset for phylogenetic reconstruction was compiled using three selection criteria: every record carrying a breed name, every record from India and further records added by farthest-point sampling on the distance matrix. Sampling continued until a total of 40 goat genomes were included. A maximum-likelihood tree was then inferred under the GTR model with gamma-distributed rate variation in VeryFastTree (Piñeiro et al. 2020), which implements the FastTree 2 method (Price et al. 2010). Local support was estimated by the Shimodaira-Hasegawa test (Shimodaira and Hasegawa 1999) implemented in the software. The tree was rooted at the midpoint of the outgroup branch.

### 2.5. Read-level verification

The assembled sequence was verified using the original sequencing reads. Both mate files were read in full, and every read carrying an exact 31-mer of the assembled genome was retained, counting both strands. Retained reads were placed on the genome by their first exact 31-mer match. Per-base depth and per-base counts of A, C, G and T were accumulated from bases with Phred quality scores of 30 or higher and reads carrying more than two mismatches to the genome were excluded from those counts and examined separately. Run lengths at the three homopolymer sites were counted from the reads spanning each entire homopolymer tract with 20 bases of flanking sequence on each side. Positions with a depth of 100 or more and a minor allele frequency of at least 1% were listed, and a minor allele was accepted only if it appeared in at least five reads from each DNA strand (forward and reverse reads), because a true variant is present on both strands, whereas many sequencing errors occur on one strand only.

## 3. Results

### 3.1. Assembly of the mitochondrial genome from the reads

Of the 291,445,480 reads in the two mate files, 90,306 carried an exact 31-mer of the goat reference mitogenome, which is 0.031% of the library (Table 1). Those reads yielded 16,494 canonical 121-mers above the abundance threshold, compared with the expected 16,640 for a circular genome of that length. Extension from the most abundant k-mer returned to its starting point after 16,640 bases, yielding a circular sequence without manual joining. The median and minimum 121-mer coverage across the circular genome were 116 and 5, respectively, with the minimum in the 121-mers spanning the cytosine run in the 16S rRNA gene (reference position 1,109). The assembly is stable with respect to its parameters. Assembly initiated from three different k-mers yielded identical sequences. Assembly using a k-mer size of 99 also yielded a circular sequence of 16,641 bp, which differed from the assembly generated using a k-mer size of 121 only by an additional cytosine in the homopolymer tract within the 16S rRNA gene. With a k-mer size of 141, the k-mer coverage provided by the 151-bp reads was insufficient and extension stopped before closure.

### 3.2. Genome organization

The reconstructed genome is 16,640 bp in length with a GC content of 39.1%. It comprises the 37 genes characteristic of vertebrate mitochondrial genomes, namely, 13 protein-coding genes, 22 tRNA genes and two rRNA genes, together with a control region of 1,212 bp (Fig. 2; Table 2). Protein-coding genes occupy 11,401 bp, tRNA genes 1,512 bp and rRNA genes 2,527 bp. Only 60 bp lie outside annotated features.

**Fig. 2.**
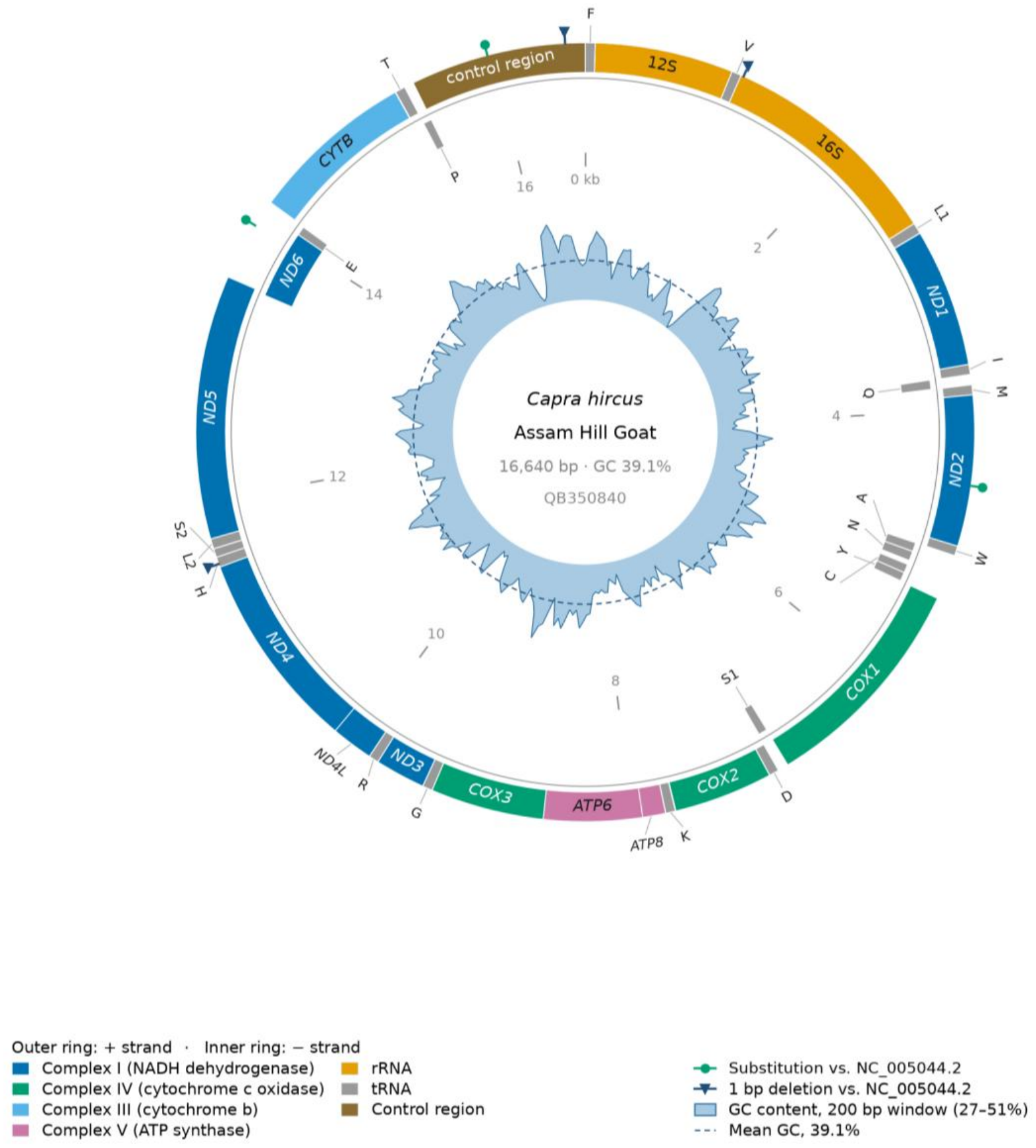
Annotated circular map of the 16,640 bp mitogenome QB350840. The outer ring carries genes on the heavy strand and the inner ring genes on the light strand. Transfer RNA genes are labelled by the one-letter amino acid code, with L1 for tRNA-Leu(UUR), L2 for tRNA-Leu(CUN), S1 for tRNA-Ser(UCN) and S2 for tRNA-Ser(AGY). The inner blue track is the GC content in 200 bp sliding windows, which ranged from 27% to 51%, and the dashed circle marks the genome mean of 39.1%. Green circles mark the three substitutions and dark blue triangles the three single-base deletions at which QB350840 differs from NC_005044.2

**Table 2.**
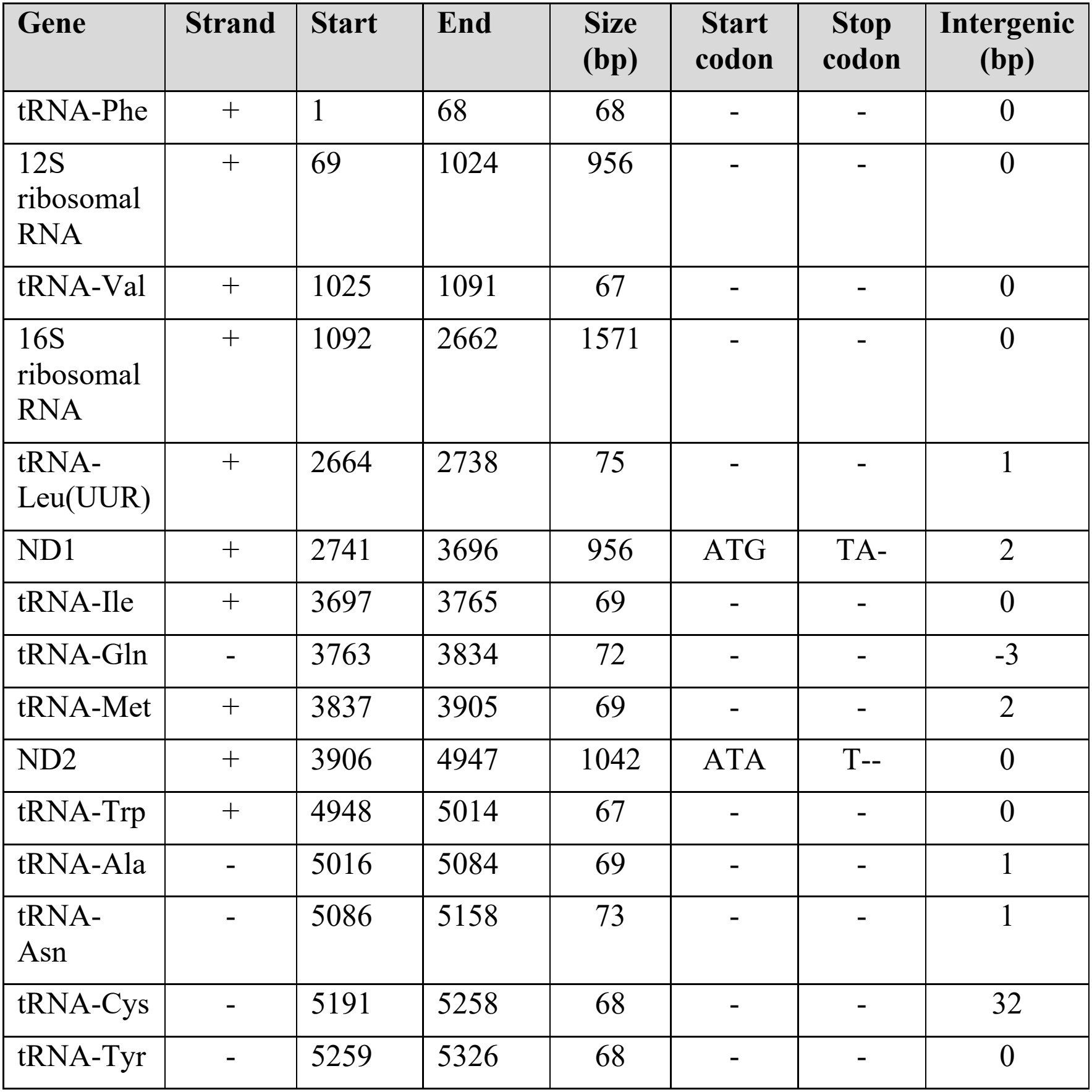
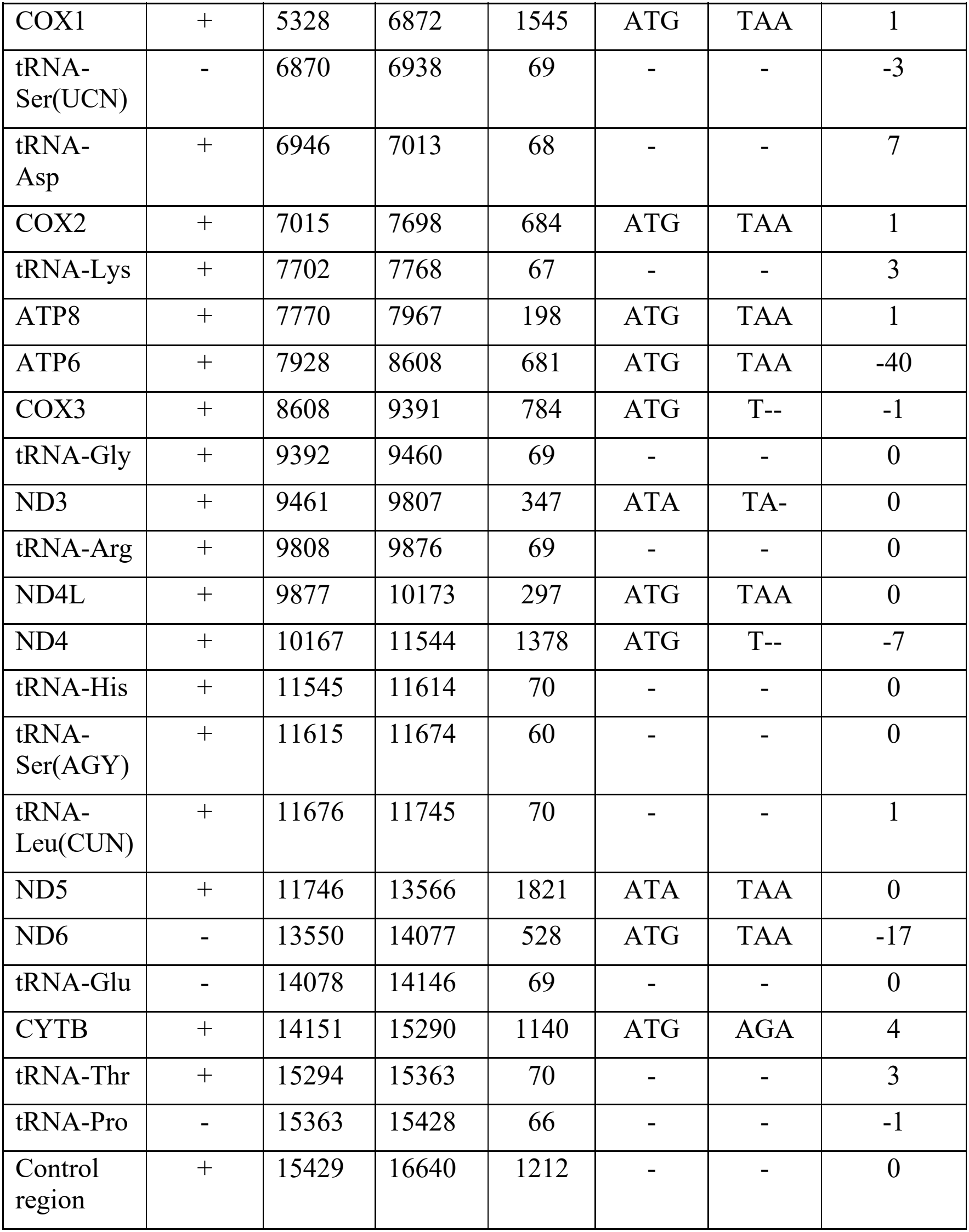
Gene content of the mitochondrial genome of QB350840. Positions are given in the coordinates of the reconstructed genome. The intergenic column gives the number of bases between a feature and the preceding one, and a negative value indicates an overlap. Incomplete stop codons are shown as T−- and TA−.

| **Gene** | **Strand** | **Start** | **End** | **Size (bp)** | **Start codon** | **Stop codon** | **Intergenic (bp)** |
|---|---|---|---|---|---|---|---|
| tRNA-Phe | + | 1 | 68 | 68 | - | - | 0 |
| 12S ribosomal RNA | + | 69 | 1024 | 956 | - | - | 0 |
| tRNA-Val | + | 1025 | 1091 | 67 | - | - | 0 |
| 16S ribosomal RNA | + | 1092 | 2662 | 1571 | - | - | 0 |
| tRNA-Leu(UUR) | + | 2664 | 2738 | 75 | - | - | 1 |
| ND1 | + | 2741 | 3696 | 956 | ATG | TA- | 2 |
| tRNA-Ile | + | 3697 | 3765 | 69 | - | - | 0 |
| tRNA-Gln | - | 3763 | 3834 | 72 | - | - | -3 |
| tRNA-Met | + | 3837 | 3905 | 69 | - | - | 2 |
| ND2 | + | 3906 | 4947 | 1042 | ATA | T-- | 0 |
| tRNA-Trp | + | 4948 | 5014 | 67 | - | - | 0 |
| tRNA-Ala | - | 5016 | 5084 | 69 | - | - | 1 |
| tRNA-Asn | - | 5086 | 5158 | 73 | - | - | 1 |
| tRNA-Cys | - | 5191 | 5258 | 68 | - | - | 32 |
| tRNA-Tyr | - | 5259 | 5326 | 68 | - | - | 0 |
| COX1 | + | 5328 | 6872 | 1545 | ATG | TAA | 1 |
| tRNA-Ser(UCN) | - | 6870 | 6938 | 69 | - | - | -3 |
| tRNA-Asp | + | 6946 | 7013 | 68 | - | - | 7 |
| COX2 | + | 7015 | 7698 | 684 | ATG | TAA | 1 |
| tRNA-Lys | + | 7702 | 7768 | 67 | - | - | 3 |
| ATP8 | + | 7770 | 7967 | 198 | ATG | TAA | 1 |
| ATP6 | + | 7928 | 8608 | 681 | ATG | TAA | -40 |
| COX3 | + | 8608 | 9391 | 784 | ATG | T-- | -1 |
| tRNA-Gly | + | 9392 | 9460 | 69 | - | - | 0 |
| ND3 | + | 9461 | 9807 | 347 | ATA | TA- | 0 |
| tRNA-Arg | + | 9808 | 9876 | 69 | - | - | 0 |
| ND4L | + | 9877 | 10173 | 297 | ATG | TAA | 0 |
| ND4 | + | 10167 | 11544 | 1378 | ATG | T-- | -7 |
| tRNA-His | + | 11545 | 11614 | 70 | - | - | 0 |
| tRNA-Ser(AGY) | + | 11615 | 11674 | 60 | - | - | 0 |
| tRNA-Leu(CUN) | + | 11676 | 11745 | 70 | - | - | 1 |
| ND5 | + | 11746 | 13566 | 1821 | ATA | TAA | 0 |
| ND6 | - | 13550 | 14077 | 528 | ATG | TAA | -17 |
| tRNA-Glu | - | 14078 | 14146 | 69 | - | - | 0 |
| CYTB | + | 14151 | 15290 | 1140 | ATG | AGA | 4 |
| tRNA-Thr | + | 15294 | 15363 | 70 | - | - | 3 |
| tRNA-Pro | - | 15363 | 15428 | 66 | - | - | -1 |
| Control region | + | 15429 | 16640 | 1212 | - | - | 0 |

Twenty-eight genes and the control region are encoded on the heavy strand. ND6 and eight tRNA genes are encoded on the light strand. Seven pairs of adjacent features overlap, the longest overlap being 40 bp between ATP8 and ATP6. Ten protein-coding genes use ATG as the initiation codon, whereas three use ATA: ND2, ND3, and ND5. Seven genes end with a complete TAA stop codon, and CYTB ends with AGA. Five genes terminate with incomplete stop codons: T in ND2, COX3 and ND4, and TA in ND1 and ND3. Incomplete stop codons of this kind are completed by polyadenylation after the transcript is cleaved (Ojala et al. 1981).

### 3.3. Differences from the reference mitogenome

The genome differs from NC_005044.2 at six positions (Table 3). Three are transition substitutions: T to C at reference position 4,527 in ND2, G to A at 13,964 in ND6, and C to T at 15,969 in the control region. The ND2 substitution lies at the third position of codon 207 and does not alter the encoded amino acid. The ND6 substitution lies at the second position of codon 39 and results in an alanine-to-valine substitution, the only amino acid difference from the reference across all 13 proteins.

**Table 3.** The six positions at which the mitochondrial genome of QB350840 differs from the goat reference mitogenome NC_005044.2. Positions are given in reference coordinates and bases are given on the heavy strand. ND6 is encoded on the light strand, so the heavy-strand change G to A corresponds to C to T on the coding strand.

| **Position** | **Type** | **Reference** | **This genome** | **Feature** | **Effect** |
|---|---|---|---|---|---|
| 1,109 | Deletion | C | - | 16S rRNA | One base lost from a run of 11 cytosines |
| 4,527 | Substitution | T | C | ND2 | Codon 207, third position, no amino acid change |
| 11,567 | Deletion | A | - | tRNA-His | One base lost from a run of 9 adenines |
| 13,964 | Substitution | G | A | ND6 | Codon 39, second position, alanine to valine |
| 15,969 | Substitution | C | T | Control region | Non-coding |
| 16,505 | Deletion | C | - | Control region | One base lost from a run of 8 cytosines |

The other three differences are single-base deletions, at reference positions 1,109 in the 16S rRNA gene, 11,567 in tRNA-His and 16,505 in the control region. Each deletion removes one base from a homopolymer tract: 11 cytosines, 9 adenines and 8 cytosines, respectively. Runs of identical bases are the positions at which short-read assembly most often loses or gains a base. Read support for all six positions is reported in Section 3.7.

### 3.4. Phylogenetic placement and divergence from published goat mitogenomes

In the maximum-likelihood tree of 55 mitogenomes, the sequence clusters within *Capra hircus* (Fig. 3a). The 41 domestic goat genomes and the two *Capra aegagrus* genomes form a single clade with maximal local support, separate from the six other *Capra* species. The present genome groups with two Chinese breed genomes, the Xinong Shaneng milk goat and the Jining Qing goat, with maximal support. The published Assam Hill Goat mitogenome QB018176.1 lies in the same clade of nine genomes, which also includes the goat reference NC_005044.2, three genomes from Bihar and the Meigu goat of China. The two Assam Hill Goat mitogenomes therefore cluster within the same clade but are not each other’s closest published relatives.

**Fig. 3.**
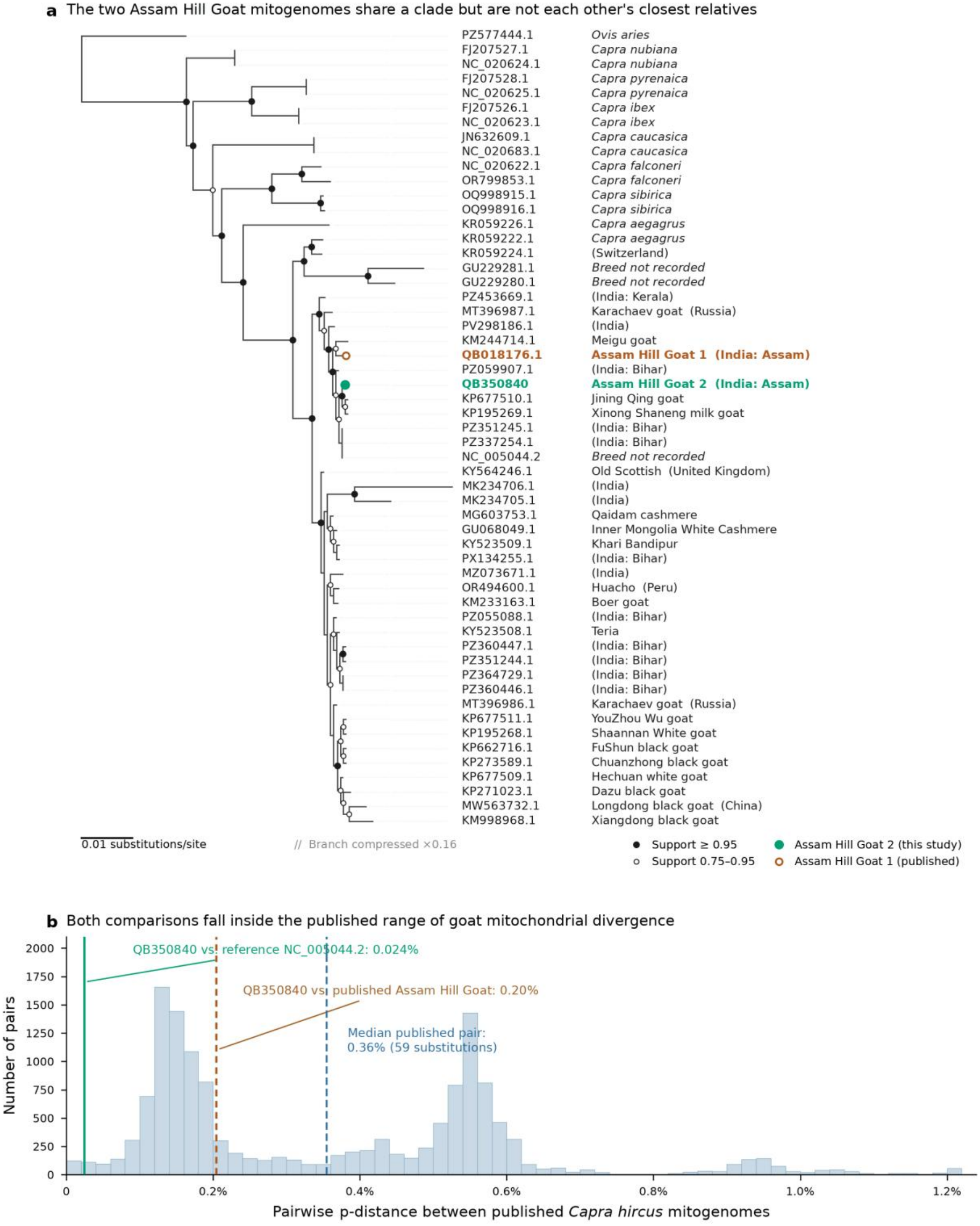
Phylogenetic placement and divergence. (a) Maximum-likelihood tree of QB350840, 40 published *Capra hircus* mitogenomes, 13 from other *Capra* species and *Ovis aries* (outgroup). Open brown circle, Assam Hill Goat 1 (QB018176.1); filled green circle, Assam Hill Goat 2 (QB350840, this study). The outgroup branch is compressed (×0.16). (b) Pairwise distances among 176 published goat mitogenomes. Lines mark the distance from QB350840 to the reference NC_005044.2 (green) and to QB018176.1 (brown), and the median (blue). Pairs above 1.22% (828, up to 3.57%) are not shown

Breed names were recorded for 21 of the 176 published genomes. Genomes of the same breed did not group together in the tree. The two Karachaev goat genomes, which were deposited with different haplogroup labels, have a common ancestor in this tree that also contains 35 other goat genomes.

Pairwise comparison of the 176 published goat mitogenomes yielded 15,400 distances. The median pairwise sequence divergence is 0.36%, corresponding to 59 substitutions, and the largest distance is 3.57% (Fig. 3b). The present genome differs from NC_005044.2 at four aligned positions, corresponding to a sequence divergence of 0.024%. Direct comparison of the two sequences without a multiple alignment gives three substitutions and three single-base deletions (Table 3). The discrepancy between the two counts arises from the gap placement in the alignment. The closest published relatives of the present genome are MT683864.1 and MT683865.1, each differing at two positions. Comparable levels of sequence divergence are also observed among other published mitogenomes. Of the 15,400 published pairs, 197 (1.3%) differ by six sites or fewer and 16 of the 176 published genomes lie within six sites of NC_005044.2.

### 3.5. Comparison with the published Assam Hill Goat mitogenome

The present mitogenome differs from the previously reported Assam Hill Goat mitogenome QB018176.1 by 34 substitutions and no indels. This corresponds to 0.204% of the genome, or one difference every 489 bp, which is below the median of 59 differences between published goat mitogenomes (Fig. 3b). Twenty-seven of the differences are transitions and seven are transversions, with a transition-to-transversion ratio of 3.9. They are spread across the genome, with 21 in protein-coding genes, 9 in rRNA genes, 3 in tRNA genes and 1 in the control region (Online Resource 1, Table S1). Substitution density per kilobase is highest in rRNA genes (3.56), followed by tRNA genes (1.98) and protein-coding genes (1.84). The control region has the lowest substitution density (0.83).

Of the 21 differences in protein-coding genes, 14 are synonymous, whereas 7 are nonsynonymous. Fourteen lie at third codon positions, four at first positions and three at second positions. All seven amino acid differences occur in NADH dehydrogenase subunits. They are Gln34Arg, Gln134Arg, Met153Ile and Val174Leu in ND1, Phe281Leu in ND2, and Cys42Tyr and Ile451Met in ND5. The cytochrome c oxidase subunits, the ATP synthase subunits and cytochrome b show no amino acid differences between the two genomes. At each of the seven variable amino acid positions, the present genome carries the reference residue, whereas QB018176.1 carries the alternative residue. At five of the seven, that residue is also the one found in nearly all published goat mitogenomes; at the two in ND5, it is the less common residue (Fig. 4; Online Resource 1, Table S1). Across all 13 proteins, the present genome is identical to the reference apart from ND6 Ala39Val, and QB018176.1 carries valine at that position as well. The single amino acid difference from the reference is therefore shared by both Assam Hill Goat mitogenomes.

**Fig. 4.**
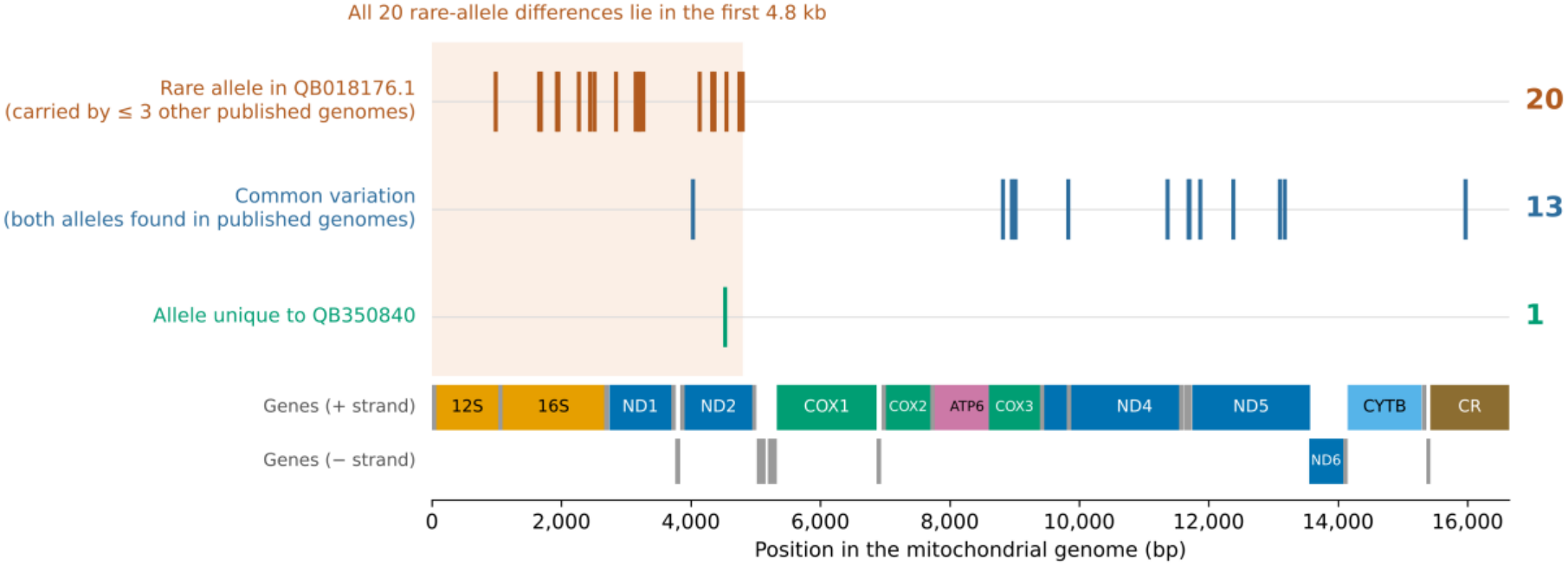
The 34 positions at which QB350840 and QB018176.1 differ. Brown, rare alleles of QB018176.1 (found in ≤3 other published genomes; 20 positions); blue, both alleles common among published genomes (13); green, an allele unique to QB350840 (one position, ND2). The gene map is shown below; CR, control region. Positions follow QB350840 numbering; details in Online Resource 1, Table S1

The 34 positions were subsequently compared across 176 published genomes (Fig. 4; Online Resource 1, Table S1). In 21 of them, the genome reported here carries the predominant allele among published goat mitogenomes. At 12 positions, the allele of QB018176.1 is absent from all other published mitogenomes and at eight more, it occurs in one to three other published mitogenomes. All 20 of those positions lie between 979 and 4,799, within the first 4.8 kb of the molecule. Twelve positions form a block at which both alleles are common. There, the genome reported here carries the less common allele, present in 35 to 49 of the 176 genomes at each position, among them the two that form its sister group in the tree. At one further position, 15,967 in the control region, both alleles are also common, and the genome reported here carries the more frequent one (112 of 176 genomes). One position, 4,526 in ND2, contains an allele absent from all previously published mitogenomes. Read depth across the 34 positions ranges from 555 to 804, and the allele reported here is carried by 97.5% to 100% of reads at each of them.

### 3.6. Base composition and codon usage

The genome has an A+T content of 60.9%. Base frequencies are A 33.6%, T 27.3%, C 26.0% and G 13.1%. AT skew is positive at 0.10 and GC skew is negative at −0.33. Each region examined follows the same pattern (Fig. 5b). The rRNA genes have the highest AT skew at 0.22 and the protein-coding genes the most negative GC skew at −0.36.

**Fig. 5.**
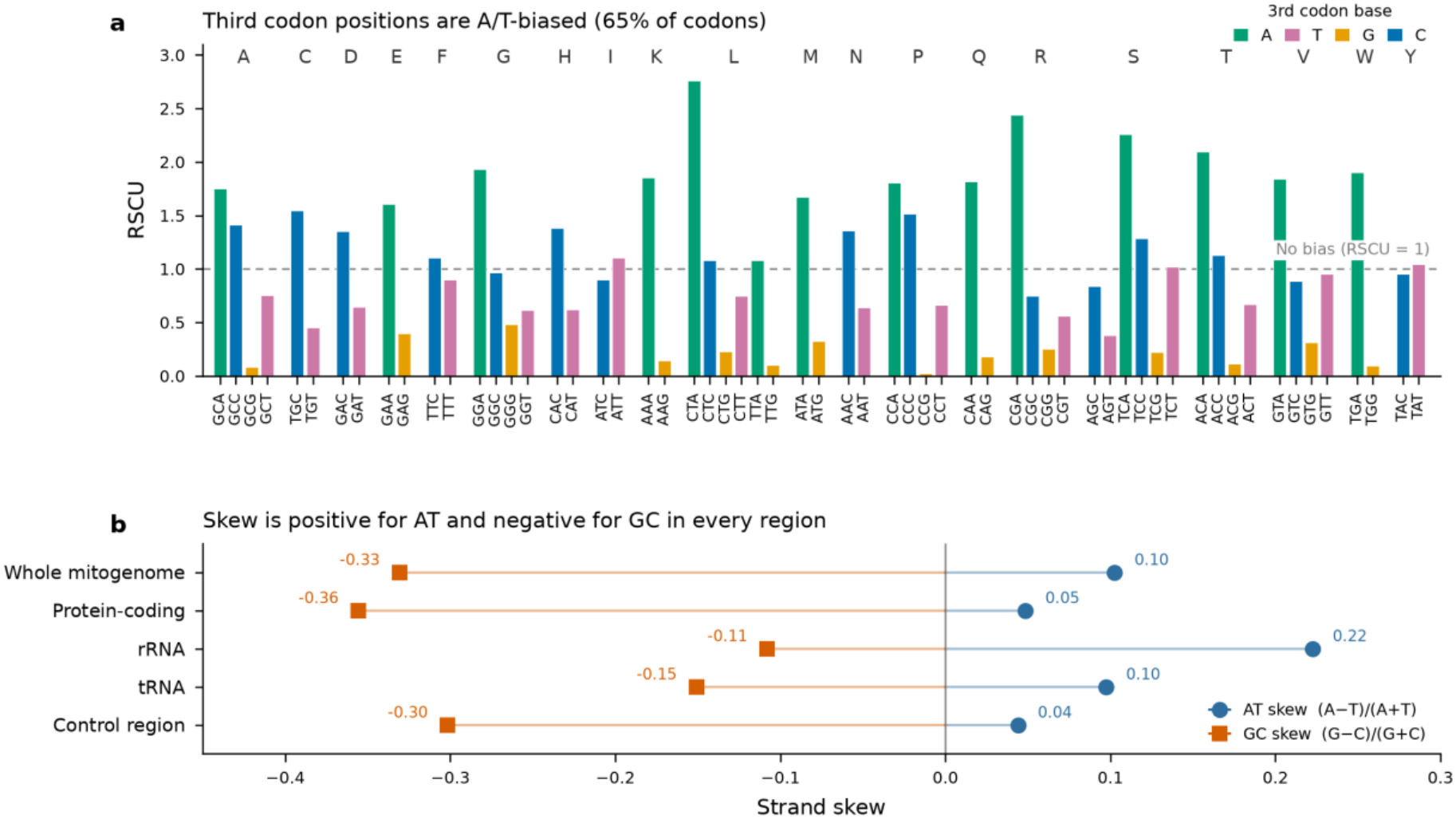
Codon usage and base composition. (a) Relative synonymous codon usage (RSCU) of the 13 protein-coding genes (3,790 codons, stop codons excluded), grouped by amino acid and coloured by third codon base. The dashed line marks no bias (RSCU = 1). (b) AT and GC skew for the whole mitogenome and each feature class

The 13 protein-coding genes contain 3,790 codons, excluding stop codons. Of these codons, 65% end in A or T. The mean relative synonymous codon usage is 1.92 for codons ending in A and 0.21 for codons ending in G. The leucine-encoding codon CTA is both the most frequent codon, with 276 occurrences, and the most over-represented, with an RSCU value of 2.76 (Fig. 5a).

### 3.7. Read-level verification

The sequencing reads were subsequently used to verify the assembled sequence at single-nucleotide resolution. All placed reads yielded a mean depth of 750-fold with a minimum of 104-fold. Restricting the analysis to bases with Phred quality scores of at least 30 in reads containing no more than two mismatches yielded mean and minimum depths of 673-fold and 71-fold, respectively (Table 1; Fig. 6a). Every position tested below lies in well-covered sequence.

**Fig. 6.**
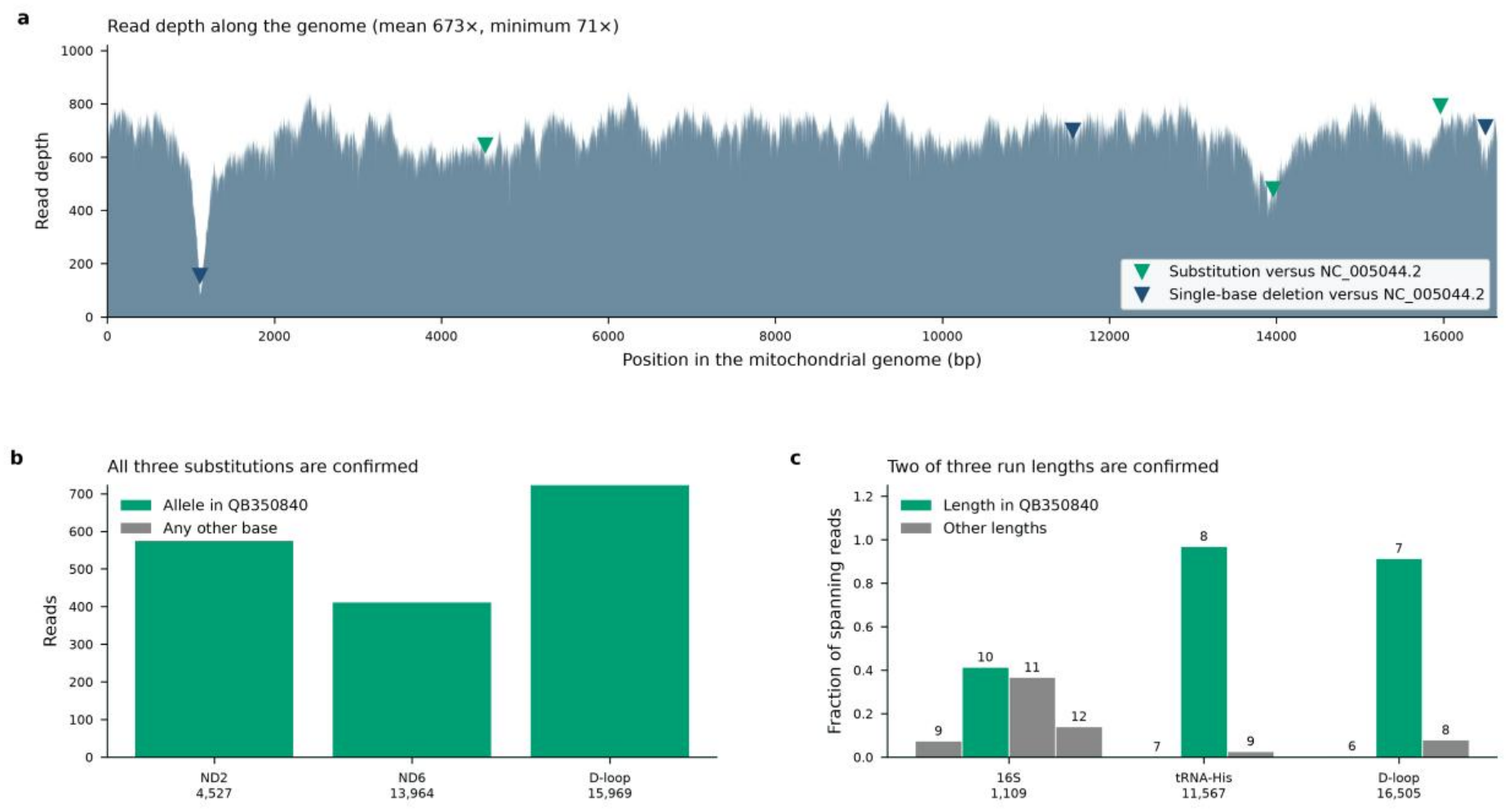
Read-level verification of the assembled sequence. (a) Per-base depth around the entire circular genome, representing bases of Phred 30 and above (mismatches ≤ 2). Triangles mark the six differences from NC_005044.2: substitutions in green, deletions in dark blue. (b) Reads carrying the base of QB350840 (green) or any other base (grey) at each of the three substitutions. (c) Run lengths among reads spanning each of the three homopolymer sites, with the length in QB350840 in green and other lengths in grey

All three substitutions are supported by the sequencing reads. At reference position 4,527 in ND2, 573 of 575 reads carry the base reported here. At 13,964 in ND6, the count is 411 of 411, and at 15,969 in the control region it is 722 of 722 (Fig. 6b). The ND2 substitution is particularly noteworthy because it is absent from all 176 published goat mitogenomes examined. Although the reference sequence was used for mitochondrial read recruitment, the strong read-level support for this ND2 substitution provides further evidence for the authenticity of the assembled sequence. Two of the three deletions are supported by the sequencing reads. At the tRNA-His run, 495 of 510 spanning reads carry the eight adenines reported here. At the control region run, 356 of 389 carry seven cytosines. In contrast, the homopolymer tract within the 16S rRNA gene exhibits variation in length; of 106 spanning reads, 44 carry ten cytosines, 39 carry eleven, 15 carry twelve and 8 carry nine (Fig. 6c). The length of this homopolymer tract remains unresolved, with ten cytosines representing the most frequently observed length rather than an unambiguous consensus.

The per-base counts were also used to identify potential heteroplasmic sites. Fifty-five positions had a minor allele frequency of at least 1% at a sequencing depth of at least 100-fold, 18 reached a frequency of 2% and none reached 10%. Twelve of these were supported by at least five reads from each DNA strand. At eleven of those, the minor allele is carried mostly by reads that share further differences from the genome, as expected for reads from nuclear copies of mitochondrial sequence (NUMTs) rather than for independent sequencing errors. The exception is position 15,973 of QB350840 (reference position 15,975) in the control region, where cytosine is replaced by thymine in 8.5% of 729 reads, 36 on the forward strand and 26 on the reverse, and 60 of those 62 reads carry no other difference. This position represents the only candidate heteroplasmic site identified in this animal.

## 4. Discussion

The complete mitochondrial genome of this Assam Hill Goat was assembled as a complete circular sequence from existing whole-genome sequencing reads, without additional sequencing (Hahn et al. 2013). This was possible because cells contain multiple copies of the mitochondrial genome, resulting in a greater mitochondrial than nuclear sequencing depth in whole-genome libraries (Robin and Wong 1988). In this study, only 0.031% of the reads provided 673-fold coverage of the mitochondrial genome. The reference sequence was required only for mitochondrial read recruitment, and the assembled sequence was subsequently verified using the same reads. The annotated sequence provides a record of the animal’s mitochondrial gene content, and its strong read-level support makes it suitable for maternal lineage assignment (Colli et al. 2015). It differs from the goat reference NC_005044.2 by three substitutions and three single-base deletions, and from QB018176.1, the only other mitochondrial genome deposited for the breed, by 34 substitutions.

### 4.1. Divergence from published goat mitogenomes

The occurrence of only three substitutions across 16,640 bp indicates a high degree of sequence similarity between the two independently sampled goats. By comparison, the median pairwise difference among published goat mitogenomes is 59 positions, so the present sequence is much closer to the reference than most published goat mitogenomes are to one another. Comparable values are common among the published genomes themselves, where 1.3% of pairs fall within six sites of each other, and 16 of the 176 mitogenomes differ from the reference at no more than six sites. Haplogroup A, which accounts for more than 90% of domestic goats, is distributed worldwide (Naderi et al. 2007, 2008; Colli et al. 2015), so close matches between unrelated animals are expected; duplicate or near-duplicate submissions also contribute to the lower tail of the divergence distribution (Yao et al. 2009). The substitution at reference position 4,527 is absent from the published goat mitogenomes examined but is supported by 573 of 575 sequencing reads, providing further evidence for the authenticity of the assembled sequence. This animal belongs to a maternal lineage close to the reference, which is itself a mitochondrial sequence type commonly represented among domestic goats.

### 4.2. Within-breed and between-breed divergence

The two Assam Hill Goat mitogenomes differ by 34 nucleotide substitutions. This divergence exceeds that between the newly assembled mitogenome and the reference, which differ by three substitutions. It is of the same order as the median difference between published goat genomes, which is 59 substitutions. The closest published relative of QB018176.1 is not the mitogenome reported in the present study (QB350840). Its nearest published relative differs from it by 32 substitutions.

The alleles at the 34 variable positions differ in their frequencies among the published mitogenomes. Twenty of these differences involve alleles in QB018176.1 that are rare or absent among other published mitogenomes, and at each of those, the genome reported here carries the common allele with read support above 97%. Thirteen represent common sequence variants at positions where both alleles are frequent, and those are the differences that carry maternal lineage information. The remaining position, in ND2, carries an allele found only in QB350840. A similar pattern is observed for the seven amino acid differences. Five are associated with alleles carried by at most one other published genome, and only the two in ND5 fall at positions where both alleles are common. Estimates of mitochondrial sequence divergence may therefore reflect both biological variation and the reliability of the individual sequence records (Bandelt et al. 2002). Sequencing errors and nuclear copies of mitochondrial sequence have been documented among deposited goat mitogenomes (Hassanin et al. 2010). Reads are available here for one of the two genomes, so the origin of the rare alleles in the other record cannot be established.

This pattern is consistent with the known distribution of maternal lineages in domestic goats. Domestic goat maternal haplogroups are distributed across continents, and breeds are generally not monophyletic for them (Luikart et al. 2001; Naderi et al. 2007). A breed is defined by phenotype, husbandry and geography, while the mitochondrial haplotype reflects maternal ancestry. Two animals of one breed can therefore carry mitochondrial haplotypes that diverged before breed formation. A single mitochondrial genome does not characterize a breed and breed assignment should not be attempted from mitochondrial sequence alone.

Characterizing the maternal diversity of the Assam Hill Goat will require a larger number of samples from animals across its home tract (Joshi et al. 2004). The two genomes now available give a preliminary estimate of the within-breed range and provide a basis for future population-level investigations.

### 4.3. Limitations

The length of the cytosine run at reference position 1,109 remains unresolved, because reads spanning it carry nine to twelve cytosines in similar proportions, and the published mitogenomes differ in the length of this run. Homopolymer tracts are a known source of insertion and deletion errors in Illumina reads (Minoche et al. 2011). The assembly follows the most abundant path through the k-mer graph. Consequently, variants present in a minority of mitochondrial molecules may not be represented in the assembly but may be detected through per-base read counts (Stewart and Chinnery 2015). The candidate heteroplasmic site is supported solely by read-level evidence and was not independently confirmed, for example by Sanger sequencing; low-level heteroplasmy calls from massively parallel sequencing are sensitive to sequencing and alignment artefacts (Just et al. 2015).

The comparative set is limited to complete mitogenomes deposited in GenBank. Representation in public databases is uneven across breeds and geographical regions. The divergence distribution in Fig. 3b reflects the deposited mitogenomes rather than the broader goat populations. Some deposited records are near-duplicates of one another, which may contribute to an over-representation of low divergence values. The tree uses 55 sequences, chosen to include every published goat genome with a breed name, every published goat genome from India and additional genomes spanning the observed diversity. Haplogroup assignment was not attempted, as that requires the reference panels used in haplogroup studies (Naderi et al. 2007). Only 21 of the published genomes carry a breed name, so comparisons between breeds are limited to this subset.

## 5. Conclusion

The mitochondrial genome reported here was assembled from existing whole-genome sequencing data. Extension through the k-mer graph yielded a circular genome of 16,640 bp, with a GC content of 39.1% and the 37 genes and the control region expected of a vertebrate mitochondrial genome. It is the second complete mitochondrial genome reported for this breed.

Six positions separate the sequence from the goat reference: three nucleotide substitutions and three single-base deletions, with each deletion occurring within a homopolymer tract. One substitution changes an amino acid in ND6. The assembled mitogenome differs from the previously deposited mitogenome of the same breed by 34 substitutions, and neither is the other’s closest published relative. Breed identity and mitochondrial haplotype therefore reflect distinct aspects of genetic characterization in the Assam Hill Goat, as in domestic goats generally. Of the 34 substitutions, 21 occur in protein-coding genes and seven result in amino acid substitutions in ND1, ND2 or ND5. At each of these seven positions, the assembled genome retains the reference residue. The only amino acid difference between the assembled genome and the reference, ND6 Ala39Val, is shared with the published Assam Hill Goat genome.

Read-level evidence supports all sequence differences from the reference except one: the length of a cytosine homopolymer tract within the 16S rRNA gene, for which the most frequently observed length is reported. The ND2 substitution, absent from the previously published goat mitogenomes examined, is supported by nearly all sequencing reads covering this position. The newly assembled and annotated mitogenome provides an additional genomic resource for investigating maternal ancestry and mitochondrial diversity within the Assam Hill Goat.

## Declarations

### Ethics approval

Blood collection was approved by the Institutional Animal Ethics Committee of and was performed in accordance with the guidelines of the Committee for Control and Supervision of Experiments on Animals (CCSEA), India.

### Consent to participate

Not applicable.

### Consent for publication

Not applicable.

### Data availability

The raw sequencing reads are available in the NCBI Sequence Read Archive under BioProject accession PRJNA1393759. The annotated mitochondrial genome is available in GenBank under accession QB350840.

### Code availability

Analyses used pyfamsa 0.7.0, VeryFastTree 4.0.4.1 and Biopython 1.88 (Cock et al. 2009). The custom Python scripts used for read recruitment, assembly and read-level verification are available from the corresponding author on reasonable request.

### Authors’ contributions

LMB: Study planning, data analysis and manuscript writing; AKS, MD: Manuscript writing and review; MN, SK and JT: Sampling and manuscript writing; PB, AD, DB: Manuscript review and correction. All authors read and approved the final manuscript.

## References

Andrews S (2010) FastQC: a quality control tool for high throughput sequence data. Babraham Bioinformatics, Cambridge, UK. https://www.bioinformatics.babraham.ac.uk/projects/fastqc/. Accessed 3 December 2026

Bandelt HJ, Quintana-Murci L, Salas A, Macaulay V (2002) The fingerprint of phantom mutations in mitochondrial DNA data. Am J Hum Genet 71:1150–1160. 10.1086/344397

Barrell BG, Bankier AT, Drouin J (1979) A different genetic code in human mitochondria. Nature 282:189–194. 10.1038/282189a0

Boore JL (1999) Animal mitochondrial genomes. Nucleic Acids Res 27:1767–1780. 10.1093/nar/27.8.1767

Chen S, Zhou Y, Chen Y, Gu J (2018) fastp: an ultra-fast all-in-one FASTQ preprocessor. Bioinformatics 34:i884–i890. 10.1093/bioinformatics/bty560

Cock PJA, Antao T, Chang JT, et al (2009) Biopython: freely available Python tools for computational molecular biology and bioinformatics. Bioinformatics 25:1422–1423. 10.1093/bioinformatics/btp163

Colli L, Lancioni H, Cardinali I, et al (2015) Whole mitochondrial genomes unveil the impact of domestication on goat matrilineal variability. BMC Genomics 16:1115. 10.1186/s12864-015-2342-2

Compeau PEC, Pevzner PA, Tesler G (2011) How to apply de Bruijn graphs to genome assembly. Nat Biotechnol 29:987–991. 10.1038/nbt.2023

Deorowicz S, Debudaj-Grabysz A, Gudyś A (2016) FAMSA: fast and accurate multiple sequence alignment of huge protein families. Sci Rep 6:33964. 10.1038/srep33964

Dierckxsens N, Mardulyn P, Smits G (2017) NOVOPlasty: de novo assembly of organelle genomes from whole genome data. Nucleic Acids Res 45:e18. 10.1093/nar/gkw955

Government of Assam (2019) Assam goat breeding policy, 2019. Department of Animal Husbandry and Veterinary, Guwahati, India. https://veterinary.assam.gov.in/sites/default/files/swf_utility_folder/departments/ahvetdir_webcomindia_org_oid_4/menu/document/assam_goat_breeding_policy2019.pdf. Accessed 3 December 2026

Hahn C, Bachmann L, Chevreux B (2013) Reconstructing mitochondrial genomes directly from genomic next-generation sequencing reads—a baiting and iterative mapping approach. Nucleic Acids Res 41:e129. 10.1093/nar/gkt371

Hassanin A, Bonillo C, Nguyen BX, Cruaud C (2010) Comparisons between mitochondrial genomes of domestic goat (Capra hircus) reveal the presence of numts and multiple sequencing errors. Mitochondrial DNA 21:68–76. 10.3109/19401736.2010.490583

Hazkani-Covo E, Zeller RM, Martin W (2010) Molecular poltergeists: mitochondrial DNA copies (numts) in sequenced nuclear genomes. PLoS Genet 6:e1000834. 10.1371/journal.pgen.1000834

ICAR-NBAGR (2018) Assam Hill goat: registered breed accession INDIA_GOAT_0213_ASSAMHILL_06031. ICAR-National Bureau of Animal Genetic Resources, Karnal, India. https://nbagr.icar.gov.in/en/assam-hill/. Accessed 3 December 2026

Jin JJ, Yu WB, Yang JB, Song Y, dePamphilis CW, Yi TS, Li DZ (2020) GetOrganelle: a fast and versatile toolkit for accurate de novo assembly of organelle genomes. Genome Biol 21:241. 10.1186/s13059-020-02154-5

Joshi MB, Rout PK, Mandal AK, Tyler-Smith C, Singh L, Thangaraj K (2004) Phylogeography and origin of Indian domestic goats. Mol Biol Evol 21:454–462. 10.1093/molbev/msh038

Just RS, Irwin JA, Parson W (2015) Mitochondrial DNA heteroplasmy in the emerging field of massively parallel sequencing. Forensic Sci Int Genet 18:131–139. 10.1016/j.fsigen.2015.05.003

Luikart G, Gielly L, Excoffier L, Vigne JD, Bouvet J, Taberlet P (2001) Multiple maternal origins and weak phylogeographic structure in domestic goats. Proc Natl Acad Sci USA 98:5927–5932. 10.1073/pnas.091591198

Minoche AE, Dohm JC, Himmelbauer H (2011) Evaluation of genomic high-throughput sequencing data generated on Illumina HiSeq and Genome Analyzer systems. Genome Biol 12:R112. 10.1186/gb-2011-12-11-r112

Naderi S, Rezaei HR, Taberlet P, et al (2007) Large-scale mitochondrial DNA analysis of the domestic goat reveals six haplogroups with high diversity. PLoS ONE 2:e1012. 10.1371/journal.pone.0001012

Naderi S, Rezaei HR, Pompanon F, et al (2008) The goat domestication process inferred from large-scale mitochondrial DNA analysis of wild and domestic individuals. Proc Natl Acad Sci USA 105:17659–17664. 10.1073/pnas.0804782105

Ojala D, Montoya J, Attardi G (1981) tRNA punctuation model of RNA processing in human mitochondria. Nature 290:470–474. 10.1038/290470a0

Piñeiro C, Abuín JM, Pichel JC (2020) Very Fast Tree: speeding up the estimation of phylogenies for large alignments through parallelization and vectorization strategies. Bioinformatics 36:4658–4659. 10.1093/bioinformatics/btaa582

Price MN, Dehal PS, Arkin AP (2010) FastTree 2 – approximately maximum-likelihood trees for large alignments. PLoS ONE 5:e9490. 10.1371/journal.pone.0009490

Robin ED, Wong R (1988) Mitochondrial DNA molecules and virtual number of mitochondria per cell in mammalian cells. J Cell Physiol 136:507–513. 10.1002/jcp.1041360316

Sarma L, Nahardeka N, Goswami RN, Aziz A, Zaman G, Das A, Akhtar F (2019) Non-genetic factors affecting pre-weaning growth and morphometric traits in Assam Hill goat. Vet World 12:1327–1331. 10.14202/vetworld.2019.1327-1331

Sharp PM, Tuohy TM, Mosurski KR (1986) Codon usage in yeast: cluster analysis clearly differentiates highly and lowly expressed genes. Nucleic Acids Res 14:5125–5143. 10.1093/nar/14.13.5125

Shimodaira H, Hasegawa M (1999) Multiple comparisons of log-likelihoods with applications to phylogenetic inference. Mol Biol Evol 16:1114–1116. 10.1093/oxfordjournals.molbev.a026201

Song H, Buhay JE, Whiting MF, Crandall KA (2008) Many species in one: DNA barcoding overestimates the number of species when nuclear mitochondrial pseudogenes are coamplified. Proc Natl Acad Sci USA 105:13486–13491. 10.1073/pnas.0803076105

Stewart JB, Chinnery PF (2015) The dynamics of mitochondrial DNA heteroplasmy: implications for human health and disease. Nat Rev Genet 16:530–542. 10.1038/nrg3966

Yao YG, Salas A, Logan I, Bandelt HJ (2009) mtDNA data mining in GenBank needs surveying. Am J Hum Genet 85:929–933. 10.1016/j.ajhg.2009.10.023

